# Self-amplifying RNA vaccination expands plasma cell-like memory B cells associated with durable antibody responses

**DOI:** 10.64898/2026.12.28.777067

**Authors:** Taishi Onodera, Tomohiro Takano, Saya Moriyama, Ayae Nishiyama, Takuto Nogimori, Jordan K Villa, Takayuki Matsumura, Nobuaki Sato, Kazuo Yamashita, Takuya Yamamoto, Wataru Akahata, Yoshimasa Takahashi

## Abstract

Self-amplifying RNA (saRNA) vaccines can elicit sustained antibody responses, but the cellular mechanisms underlying this durability remain unclear. Here, we performed high-dimensional profiling of antigen-reactive memory B (B_mem_) cells in participants who received either an saRNA or conventional mRNA booster. Although both vaccine platforms elicited comparable numbers of receptor-binding domain (RBD)-reactive B_mem_ cells, saRNA vaccination induced phenotypically distinct CD38⁺CD95⁺ B_mem_ cells at elevated frequencies. The frequency of these cells at steady state (day 57) was strongly associated with antibody durability over the subsequent 6-9 months. Integrated transcriptional, phenotypic, repertoire, and functional analyses identified CD38⁺CD95⁺ B_mem_ cells as a unique B_mem_ differentiation state characterized by the concurrent expression of B_mem_ cell and plasma-cell markers and an enhanced capacity for terminal differentiation. These findings reveal circulating plasma cell-like B_mem_ cells as cellular correlates of antibody durability and suggest a potential role for this subset in sustaining antibody responses.

## Introduction

Durable antibody responses are a central goal of vaccination, yet the magnitude and persistence of humoral immunity substantially vary across vaccine platforms. Live-attenuated vaccines can induce antibody responses that persist for decades, whereas responses to non-replicating vaccines often decline more rapidly^1,2,3^. This limitation became particularly evident following widespread use of COVID-19 mRNA vaccines, which induce robust antibody responses at the peak, followed by rapid contraction with waning efficacy^4,5,6^. Therefore, identifying cellular correlates of durable antibody responses remains an important issue not only for understanding the cellular mechanisms behind antibody durability but also for designing next-generation vaccines.

Long-term serological immunity is maintained primarily by long-lived plasma cells (LLPCs), which arise from germinal center (GC) reactions and can also be generated from reactivated memory B (B_mem_) cells during recall responses^7,8^. Because LLPCs reside predominantly in the bone marrow, it is difficult to directly monitor the cells in clinical studies. Antibody durability is therefore assessed largely through longitudinal measurement of serum antibody titers, requiring prolonged follow-up and providing limited insight into the cellular processes that regulate durable antibody responses. Circulating cellular correlates associated with durable antibody responses could thus provide mechanistic insight and facilitate earlier evaluation of antibody durability.

Circulating B_mem_ cells provide an accessible cellular compartment to identify such correlates. Upon antigen re-exposure, subsets of B_mem_ cells rapidly express PC signatures and differentiate into antibody-secreting cells. High-dimensional profiling has further revealed substantial phenotypic and transcriptional heterogeneity among human B_mem_ cells, accompanied by distinct differentiation potentials. Although subsets of B_mem_ cells predispose to rapid differentiation into PCs upon antigen restimulation, no circulating B_mem_ cell subset at steady state has been identified to show plasma cell signatures in both phenotypes and functions. In contrast, PC-like B-cell populations have primarily been identified within GC-like B-cell populations in secondary lymphoid tissues or following *in vitro* stimulation by CD40 ligand and IL-4 /IL-21^9,10^. Consistently, GC-derived precursors are shown to generate plasmablasts that circulate and migrate to the bone marrow and establish the LLPC compartment in mice^11^.

Unlike conventional mRNA, self-amplifying RNA (saRNA) encodes alphavirus replicase proteins that amplify intracellular RNA, thereby extending antigen expression^12,13,14,15,16,17,18^. Preclinical and clinical studies have shown that saRNA vaccines can induce more sustained antibody responses than conventional mRNA vaccines^13,15^. Whether this difference in antibody durability reflects distinct effects of the two vaccine platforms on human B-cell differentiation remains unknown. In particular, conventional detection of antigen-binding B_mem_ cells may not capture qualitative differences in B_mem_-cell states associated with antibody durability.

Here, we performed integrated phenotypic, transcriptomic, B-cell receptor (BCR) repertoire, and functional analyses of circulating B_mem_ cells following booster vaccination with the saRNA vaccine (VLPCOV-01) or the conventional mRNA vaccine (BNT162b2) in participants from a phase 1 clinical trial^13^. Despite comparable frequencies and variant breadth of RBD-specific B_mem_ cells, saRNA vaccination induced higher numbers of CD38⁺CD95⁺ B_mem_-cell population in close and selective association with subsequent antibody durability. These cells retain features of mature B_mem_ cells while concurrently exhibiting a PC-transcriptional program and an enhanced capacity for rapid antibody secretion *in vitro*. Our findings identify a human PC-like B_mem_-cell subset in both phenotypes and functions, suggesting a possible role for these circulating B_mem_ cells in durable antibody responses.

## Results

### Study cohort and design

Blood samples were collected from 34 individuals participating in the phase 1 trial of VLPCOV-01 (Supplementary Fig. 1a)^13^. Participants received either 30 μg of BNT162b2 or 0.3, 1, or 3 μg of VLPCOV-01 6–12 months after their second dose of BNT162b2. Neutralizing antibody titers were measured at days 57, 92, 183 and 274 after booster vaccination^13^, and high-dimensional B_mem_-cell profiling was performed at day 57. This time point was selected because noticeable differences between the saRNA and mRNA vaccine groups were observed at this time point and later in the persistence of anti-RBD IgG responses^13^. Consistent with questionnaire data indicating no history of SARS-CoV-2 infection, all participants remained seronegative for nucleocapsid-specific antibodies up to the time point analyzed, allowing us to assess the durability of humoral immunity elicited by booster vaccination without interference from breakthrough infection.

### saRNA and mRNA boosters elicit comparable numbers of IgG^+^ B_mem_ cells with similar phenotypic profiles

VLPCOV-01 encodes the SARS-CoV-2 spike receptor-binding domain (RBD), whereas BNT162b2 encodes the full-length spike protein^13,19^. To enable direct comparison of vaccine-induced B cells between the two groups, we identified RBD-reactive B cells using fluorescently labeled spike trimer (S-trimer) and RBD probes (Supplementary Fig. 1b). RBD-reactive B_mem_ cells were readily detected at day 57 after booster vaccination (Fig. 1b). Despite differences in antibody persistence between vaccine groups, RBD-binding IgG⁺ B_mem_ cells were present at comparable frequencies across all groups (Fig. 1b). To assess antigenic breadth, we additionally measured binding to RBDs from the BA.5, XBB.1.5, and JN.1 variants. The proportions of RBD-reactive B_mem_ cells cross-reactive with these Omicron variants were comparable between the saRNA and mRNA vaccine groups. Thus, despite differences in immunogen composition and antibody durability, both vaccines generated similar frequencies of RBD-reactive B_mem_ cells with comparable cross-reactivity to divergent Omicron variants at day 57. These findings suggest that enumerating B_mem_-cell numbers and their antigen specificity is insufficient to dissect differences in antibody persistence between the two vaccine platforms.

**Fig. 1.**
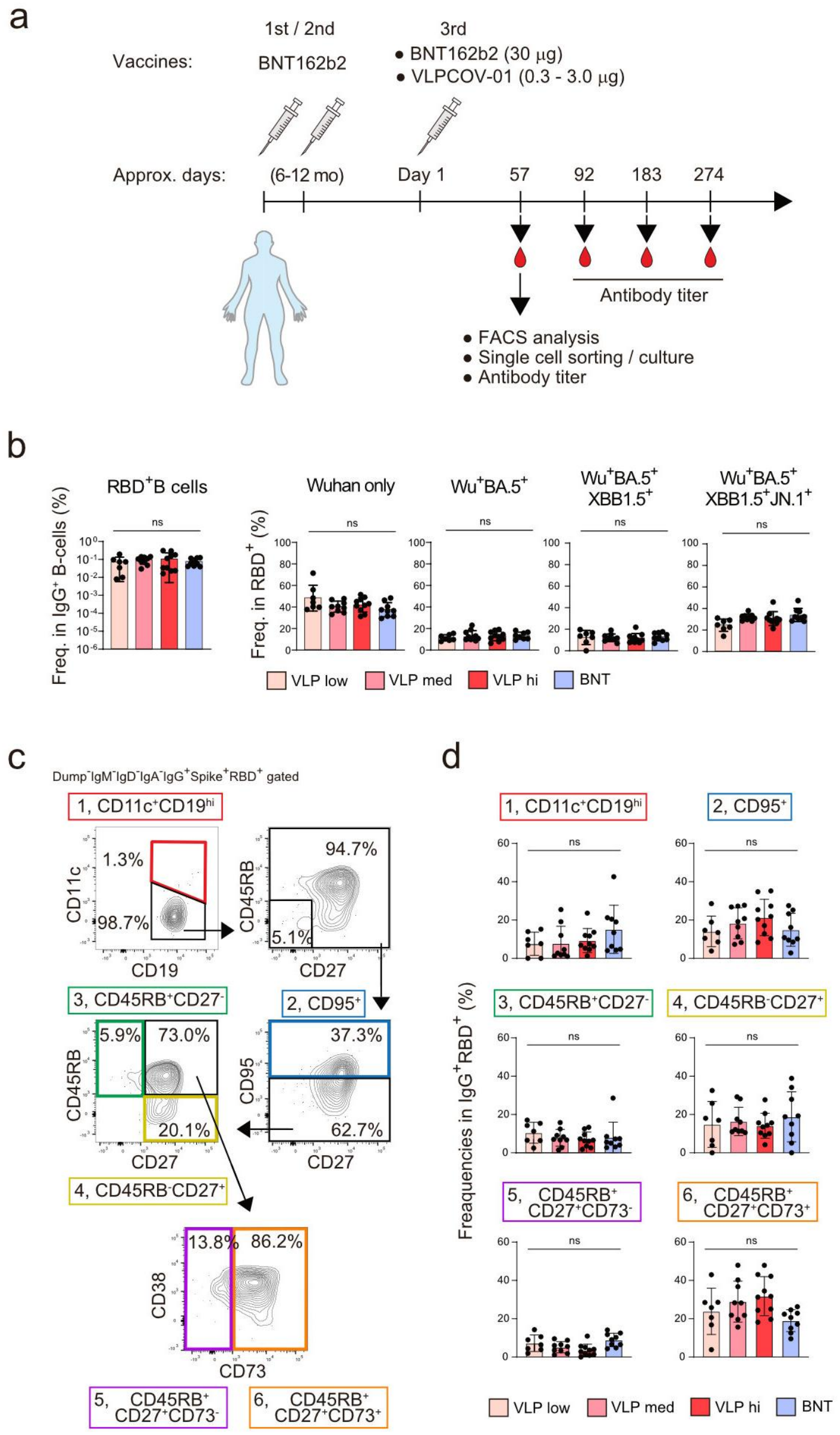
saRNA and mRNA boosters elicit comparable frequencies of RBD-binding IgG⁺ memory B cells with similar phenotypic profiles. **a** Schematic overview of the vaccination schedule, sample collection and subsequent analyses. Plasma and peripheral blood mononuclear cells (PBMCs) were collected at the indicated time points after booster vaccination. **b** Frequencies of RBD-binding IgG⁺ B_mem_ cells among total IgG⁺ B cells and their cross-reactivity with RBDs from the indicated SARS-CoV-2 variants on day 57 after booster vaccination with either 0.3 μg (VLP low), 1.0 μg (VLP med) or 3.0 μg (VLP hi) of VLPCOV-01, or 30 μg of BNT162b2 (BNT). **c** Representative flow cytometry plots showing the gating strategy used to classify RBD⁺IgG⁺ B cells into six phenotypically defined B_mem_-cell subsets based on the expression of CD11c, CD19, CD45RB, CD27, CD95 and CD73. **d** Frequencies of the six phenotypically defined B_mem_-cell subsets among RBD⁺IgG⁺ B cells in each vaccine group on day 57. Statistical analyses were performed using the Kruskal–Wallis test followed by Dunn’s post hoc test (**b, d**) ns, not significant. Source data are provided as a Source Data file.

B_mem_ cells are heterogeneous in phenotype and function^20,21,22^. Indeed, high-dimensional phenotypic analyses have successfully classified human B_mem_ cells into multiple subsets corresponding to distinct maturation states^20,21,22^. To determine whether saRNA vaccination affected the numbers of specific B_mem_-cell subsets, we applied a previously established multiparameter gating strategy to RBD-binding B_mem_ cells^21^. RBD-binding B_mem_ cells were subdivided into six populations: CD11c⁺CD19^high^ B_mem_, CD95⁺ B_mem_, CD45RB⁺CD27⁻ B_mem_, CD45RB⁻CD27⁺ B_mem_, CD45RB⁺CD27⁺CD73⁻ B_mem_, and CD45RB⁺CD27⁺CD73⁺ B_mem_ cells, based on expression of CD27, CD45RB, CD21, CD95, CD73, and CD11c (Fig. 1c). Most subsets were represented at comparable frequencies across vaccine groups, with the exception of a dose-dependent increase in the mature CD45RB⁺CD27⁺CD73⁺ B_mem_-cell fraction following saRNA vaccination (Fig. 1d). Thus, conventional B_mem_-cell classification revealed only modest differences between the two vaccine platforms, suggesting the requirement of additional phenotypic features for distinguishing B_mem_-cell states associated with antibody persistence.

### saRNA booster elicits CD38^+^ B_mem_ cells at elevated frequencies

We performed more detailed phenotypic profiling using a panel of 14 surface markers (Supplementary Fig. 1b). RBD-binding IgG⁺ B cells from all vaccine groups were concatenated with total IgG⁺ B cells and plasmablasts as reference populations and subjected to uniform manifold approximation and projection (UMAP) and FlowSOM clustering. FlowSOM analysis identified 8 clusters based on 16 phenotypic and light-scatter parameters (Fig. 2a and Supplementary Fig. 2a, b). Heatmap analysis of these parameters enabled the annotation of the 8 clusters as plasmablasts and seven mature B_mem_ cell subsets (Fig. 2b). Compared with the reference populations of total IgG⁺ B cells and plasmablasts, RBD-binding IgG⁺ B cells were preferentially distributed among clusters 2 (CD38^int^ B_mem_ cells), 6 (CD62L⁺ B_mem_ cells), and 7 (atypical B cells #1), with cluster 2 representing the predominant population (Fig. 2c). Cluster 1 (plasmablast) and cluster 8 (atypical B cells #2) were below the detection limit in all vaccine groups. Notably, the frequency of cluster 2 (CD38^int^ B_mem_ cells) was significantly higher in all three saRNA dose groups than in the mRNA group. Conversely, cluster 7 (atypical B cells #1) was more abundant in the mRNA group than in the saRNA groups.

**Fig. 2:**
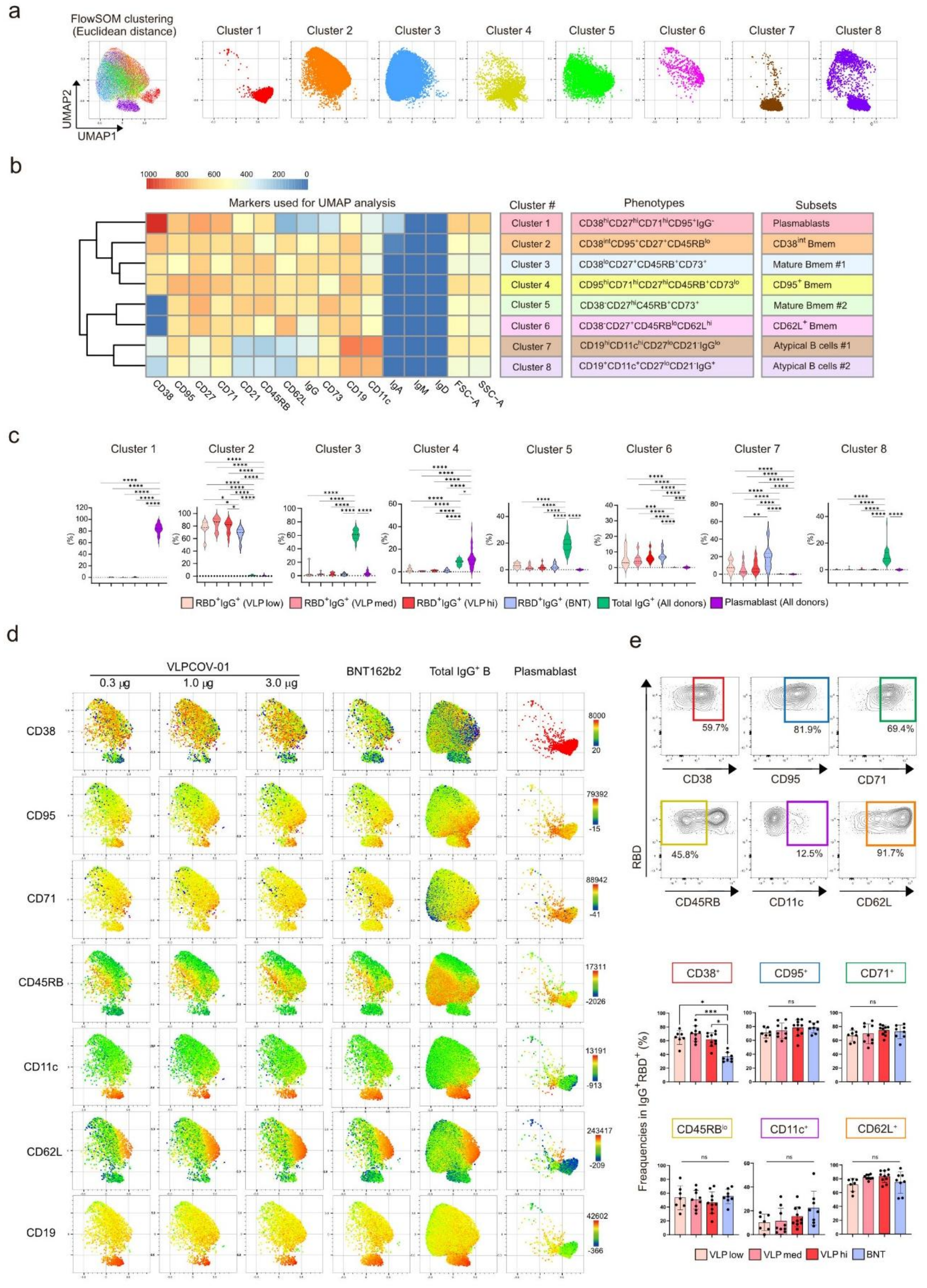
saRNA booster elicits CD38^+^ IgG⁺ B_mem_ cells at elevated frequencies. **a** UMAP visualization of B cells based on their phenotypic profiles, showing eight clusters identified by FlowSOM clustering using Euclidean distance. **b** Heatmap showing the phenotypic profiles of the eight B cell populations identified by FlowSOM analysis based on 16 parameters. RBD⁺IgG⁺ B cells from vaccinated donors were analyzed together with total IgG⁺ B cells (1,000 cells per donor) and plasmablasts (100 cells per donor), which were concatenated across all donors (n=34) and included as reference populations. **c** Frequencies of cells assigned to each cluster among RBD⁺IgG⁺ B cells in each vaccine group and in the reference populations. **d** UMAP plots of RBD⁺IgG⁺ B cells from each vaccine group, with total IgG⁺ B cells and plasmablasts shown as reference populations. Cells are colored according to the expression levels of the indicated surface markers. **e** Representative flow cytometry plots showing the gating of B cells expressing the indicated surface markers and frequencies of the corresponding subsets among RBD⁺IgG⁺ B cells in each vaccine group. Statistical analyses were performed using the Kruskal–Wallis test followed by Dunn’s multiple comparisons test and two-tailed Mann–Whitney test (**c, e**) [(c, e) \**P*<0.05, \*\**P* < 0.01, \*\*\**P* < 0.001, and \*\*\*\**P* < 0.0001]. Source data are provided as a Source Data file.

CD38 expression was broadly distributed within the IgG⁺ B cell compartment rather than confined to the plasmablast cluster, supporting their identity as mature B_mem_ cells rather than contaminating plasmablasts (Fig. 2d). Consistent with the cluster-based analysis, flow cytometric gating confirmed significantly higher frequencies of CD38⁺ cells among RBD-binding IgG⁺ B cells in all three saRNA dose groups than in the mRNA group (Fig. 2e). By contrast, the frequencies of cells expressing CD95, CD71, CD45RBlo, CD11c or CD62L did not differ significantly across vaccine groups. Together, these phenotypic analyses identify CD38⁺CD95⁺ B_mem_ cells as a distinct subset within the mature B_mem_ cell compartment that is preferentially enriched following saRNA booster.

### CD38⁺CD95⁺ B_mem_ cells are associated with subsequent antibody persistence

saRNA vaccination induces more sustained antibody responses than mRNA vaccination^13,15^. We therefore asked whether B_mem_-cell phenotypes at day 57 are associated with subsequent maintenance of serum antibody responses. We first examined the correlations between the frequencies of CD38⁺ and CD45RB⁺CD27⁺CD73⁺ B_mem_ cells on day 57 and the retention of anti-RBD IgG titers on days 92, 183 and 274 relative to day 57 (Fig. 3a). The frequency of CD45RB⁺CD27⁺CD73⁺ B_mem_ cells showed no significant correlation with antibody persistence at any of the three time points. By contrast, the frequency of CD38⁺ B_mem_ cells was significantly and positively correlated with retention of anti-RBD IgG titers at all three time points (Fig. 3a). When participants were stratified by age, this correlation was evident among non-elderly participants but not among elderly participants (Fig. 3b). CD38⁺ B_mem_ cells were heterogeneous in CD95 expression (Fig. 3c). Separate analyses of CD38⁺CD95⁺ and CD38⁺CD95⁻ B_mem_ cells revealed that the frequency of CD38⁺CD95⁺ B_mem_ cells was more strongly correlated with antibody durability than that of CD38⁺CD95⁻ B_mem_ cells (Fig. 3d). Furthermore, among the 14 phenotypically defined B_mem_-cell populations examined, CD38⁺CD95⁺ B_mem_ cells showed the strongest and most consistent correlations with subsequent antibody persistence (Fig. 3e). Together, these findings identify the abundance of CD38⁺CD95⁺ B_mem_ cells on day 57 as a cellular correlate of subsequent antibody durability.

**Fig. 3.**
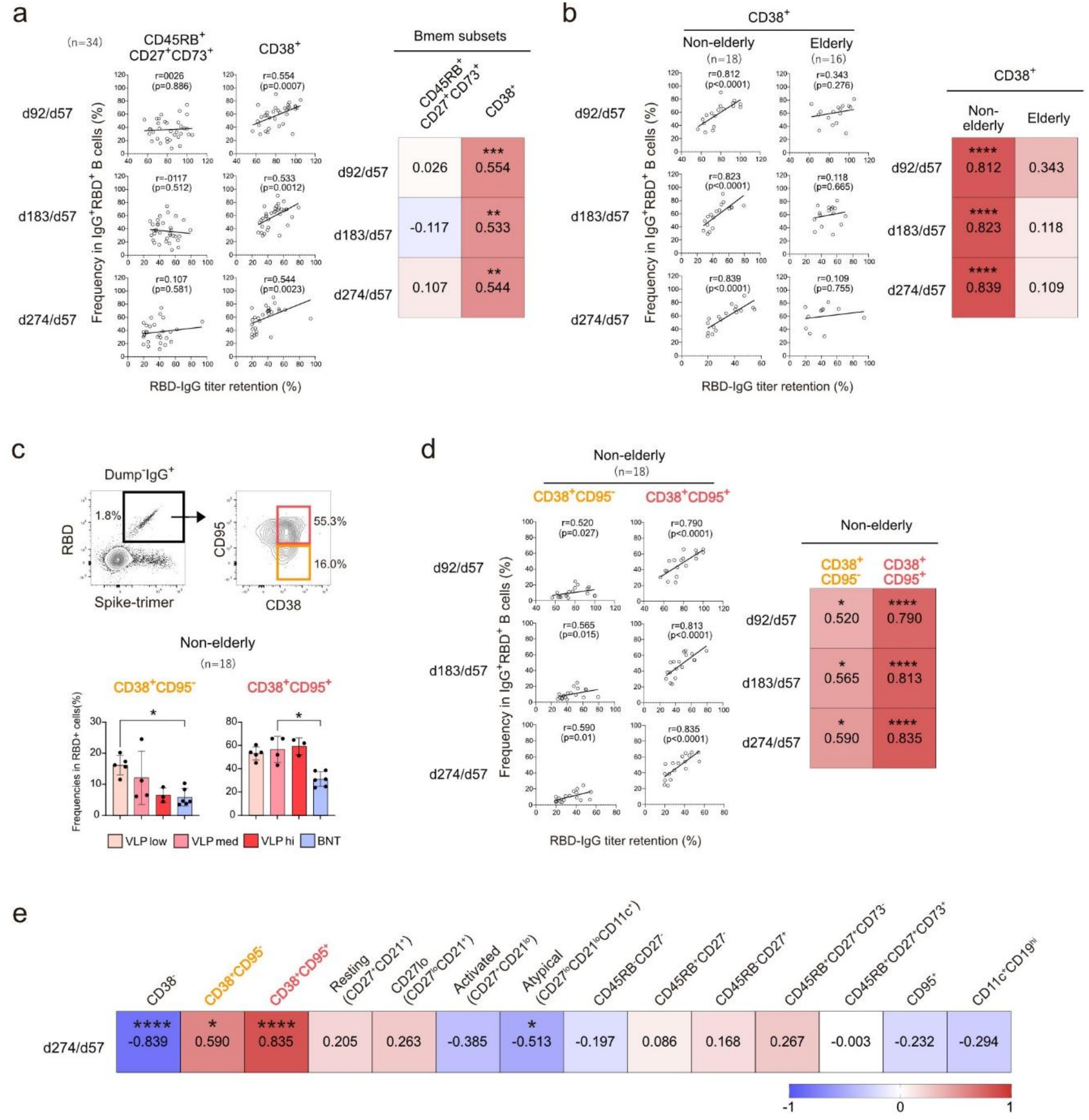
CD38⁺CD95⁺ memory B cells are associated with subsequent antibody persistence. **a** Correlations between the frequencies of the indicated B_mem_-cell subsets on day 57 and the retention of RBD-binding IgG titers at the indicated time points relative to day 57. **b** Age-stratified correlation analysis between CD38⁺ B_mem_-cell frequencies and the retention of RBD-binding IgG titers in non-elderly and elderly participants. Five of the 16 elderly participants were excluded from the correlation analysis on day 274 because they exhibited a ≥5-fold increase in RBD-binding IgG titers from day 183 to day 274, despite having undetectable nucleocapsid-specific antibody titers on day 274. **c** Representative flow cytometry plots showing the identification of CD38⁺CD95⁻ and CD38⁺CD95⁺ B_mem_ cells and the frequencies of these subsets across vaccine groups in non-elderly participants. **d** Correlations between the frequencies of CD38⁺CD95⁻ and CD38⁺CD95⁺ B_mem_ cells on day 57 and the subsequent retention of RBD-binding IgG titers in non-elderly participants. **e** Heatmap comparing the correlation coefficients between the day-57 frequencies of 14 phenotypically defined B_mem_-cell populations and the retention of RBD-binding IgG titers on day 274 relative to day 57 in non-elderly participants. Retention of RBD-binding IgG titers was calculated as (RBD-binding IgG titer at the indicated time point / RBD-binding IgG titer on day 57) × 100 and expressed as a percentage. Exact sample sizes are indicated in the figure. Statistical analyses were performed using the Kruskal–Wallis test followed by Dunn’s multiple comparisons test (**c**), Spearman’s rank order coefficient (**a, b, d, e**) [(**a–e**) \**P*<0.05, \*\**P* < 0.01, \*\*\**P* < 0.001, and \*\*\*\**P* < 0.0001]. Source data are provided as a Source Data file.

### CD38⁺CD95⁺ B_mem_ cells co-express memory B cell and plasma-cell markers

To define the molecular features of CD38⁺CD95⁺ B_mem_ cells, we purified CD38⁺CD95⁺, CD38⁺CD95⁻ and CD38⁻ B_mem_ cells, together with plasmablasts from the saRNA (n = 21) and mRNA (n = 9) vaccine groups and from COVID-19 convalescent donors (n = 3) and then performed bulk RNA sequencing (Supplementary Fig. 3a). Principal component analysis (PCA) showed that CD38⁺CD95⁺ B_mem_ cells, irrespective of vaccination or infection history, remained clearly separated from plasmablasts and clustered within the broader B_mem_-cell compartment (Fig. 4a). However, CD38⁺CD95⁺ B_mem_ cells occupied a transcriptional position closer to plasmablasts than did the other B_mem_-cell populations. No substantial segregation of CD38⁺CD95⁺ B_mem_ cells according to vaccination or infection history was observed. These findings suggest that CD38⁺CD95⁺ B_mem_ cells represent a B_mem_-cell state that is transcriptionally close to plasma cells.

**Fig. 4:**
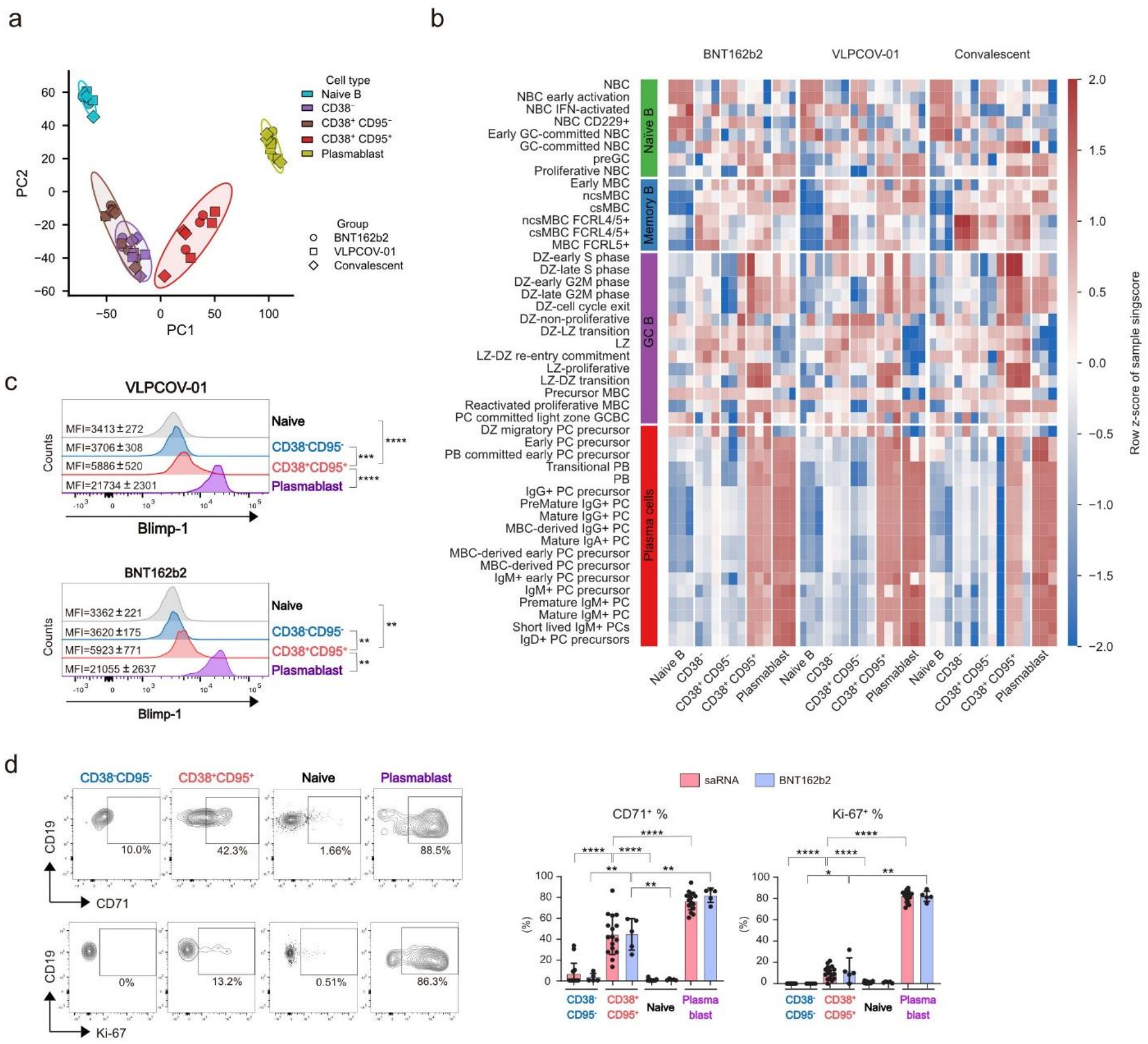
CD38⁺CD95⁺ B_mem_ cells combine memory cell identity with a plasma-cell transcriptional program. **a** Principal component analysis (PCA) of bulk RNA-seq profiles of sorted naïve B cells, B_mem_-cell subsets and plasmablasts from BNT162b2- and VLPCOV-01-vaccinated donors and COVID-19 convalescent donors. **b** Heatmap showing the similarity between sorted B-cell populations and B-cell subsets defined in a human tonsil B-cell atlas. Rows represent atlas-defined B cell subsets, and columns represent individual samples of sorted B cell populations. Colors indicate row-wise z-scores of signature scores. **C** Representative flow cytometry histograms showing Blimp-1 expression in the indicated B cell subsets from VLPCOV-01- and BNT162b2-vaccinated donors. Mean fluorescence intensity (MFI) values are shown as mean ± SD (n = 16 for VLPCOV-01 and n = 5 for BNT162b2). **d** Representative flow cytometry plots showing CD71 and Ki-67 expression (left) and frequencies of CD71⁺ and Ki-67⁺ cells within the indicated B cell subsets from VLPCOV-01- and BNT162b2-vaccinated donors (right). Statistical analyses were performed using two-sided Mann–Whitney U tests (**c, d**). \**P*<0.05, \*\**P* < 0.01, \*\*\**P* < 0.001, and \*\*\*\**P* < 0.0001. Source data are provided as a Source Data file.

We next mapped these populations onto a previously established human B-cell atlas generated by multi-omic analysis of tonsillar B cells^23^. This atlas comprises 46 B-cell states spanning naïve, B_mem_, GC, and plasma-cell compartments. Naïve B cells purified in our study mapped most closely to pre-GC naïve B-cell populations, whereas the three B_mem_-cell subsets showed greatest similarity to B_mem_ populations in the atlas (Fig. 4b). Plasmablasts mapped predominantly to plasma-cell populations. These results validated the major B-cell identities assigned by our phenotypic gating strategy.

Notably, CD38⁺CD95⁺ B_mem_ cells uniquely combined B_mem_-cell signatures with features of the plasma-cell transcriptional program (Fig. 4b). Compared with naïve B cells and other B_mem_-cell subsets, CD38⁺CD95⁺ B_mem_ cells expressed higher levels of plasma-cell-associated genes, including *PRDM1*, *XBP1*, *MZB1*, *JCHAIN,* and *PDIA4* (Supplementary Fig. 3b). They also expressed elevated levels of cell-cycle-associated genes, including *MKI67*, *CDC20,* and *TOP2A*, together with *TFRC*, which encodes the activation marker CD71. Despite this plasma-cell-associated transcriptional program, CD38⁺CD95⁺ B_mem_ cells retained expression of canonical B-cell genes, including *BANK1* and HLA genes, and remained transcriptionally distinct from plasmablasts (Fig. 4b and Supplementary Fig. 3b). Together, these data define CD38⁺CD95⁺ B_mem_ cells as a PC-like B_mem_ state in which memory cell identity coexists with partial engagement of a PC differentiation program. Among the 46 tonsillar B-cell states, CD38⁺CD95⁺ B_mem_ cells also showed similarity to GC light-zone populations, including proliferative light-zone and light-zone-to-dark-zone transition states, suggesting a relationship with recently selected and proliferating GC B cells.

Blimp-1, encoded by *PRDM1*, is a master transcriptional regulator of PC differentiation^24^. Consistent with the transcriptomic data, Blimp-1 protein expression was higher in CD38⁺CD95⁺ B_mem_ cells than in naïve and CD38⁻CD95⁻ B_mem_ cells, although it remained lower than in plasmablasts, in both the saRNA and mRNA groups (Fig. 4c and Supplementary Fig.3c). CD38⁺CD95⁺ B_mem_ cells were also enriched for CD71⁺ and Ki-67⁺ cells, further supporting a partially activated phenotype (Fig. 4d). We next analyzed BCR repertoires using the bulk RNA-seq data. CD38⁺CD95⁺ B_mem_ cells exhibited broadly similar V_H_ and V_L_ gene usage to CD38⁻CD95⁻ B_mem_ cells (Supplementary Fig. 4a). Somatic hypermutation frequencies were also generally comparable between CD38⁺CD95⁺ and other B_mem_-cell populations (Supplementary Fig. 4b, c), with gene-specific differences observed for selected V_H_ genes. These similarities suggest that PC-like CD38⁺CD95⁺ B_mem_ cells are not generated through a wholly distinct developmental pathway but share developmental origins with conventional B_mem_ cells.

### Clonal analysis reveals shared origins of CD38⁺ and CD38⁻ B_mem_ cells

To further gain insights into the developmental process of PC-like B_mem_ cells, we isolated single RBD-binding B cells from the VLPCOV-01 3.0 μg and BNT162b2 groups and generated 401 monoclonal antibodies. Of these, 169 antibodies that exhibited neutralizing activity against the ancestral SARS-CoV-2 strain (Wuhan) were selected for further analysis. We then compared neutralizing activity against the ancestral SARS-CoV-2 strain and Omicron variants BA.5, XBB.1.5, and JN.1 between antibodies derived from CD38⁺ and CD38⁻ B_mem_ cells. Neutralizing breadth against Omicron variants was modestly greater in the saRNA group, whereas overall breadth was similar between antibodies derived from CD38⁺ and CD38⁻ B_mem_ cells (Fig. 5a). Together with the bulk BCR analysis, these findings suggested that CD38⁺ and CD38⁻ B_mem_ cells may arise through overlapping developmental pathways rather than representing clonally distinct compartments. We therefore examined clonal relationships based on immunoglobulin heavy-chain CDR3 sequence similarity. Despite the relatively limited numbers of clones for which V_H_ sequences were successfully obtained (n = 71 and n = 97 in the respective groups), we identified ten clonal lineages across the saRNA and mRNA vaccine groups (Fig. 5b). In the mRNA group, four clonal lineages, each comprising two to three clones, consisted exclusively of CD38⁻ B_mem_ cells. In the saRNA group, six clonal lineages were identified: three contained only CD38⁺ B_mem_ cells and three contained both CD38⁺ and CD38⁻ B_mem_ cells, corresponding to a 9% clonotypic overlap between the two populations. Phylogenetic reconstruction of the three mixed lineages showed that CD38⁺ and CD38⁻ B_mem_ clones diverged from shared inferred precursors with comparable clonal distances (Fig. 5c). These data support a shared clonal origin of PC-like CD38⁺ and conventional CD38⁻ B_mem_ cells and are consistent with diversification into distinct B_mem_-cell states following saRNA vaccination.

**Fig. 5:**
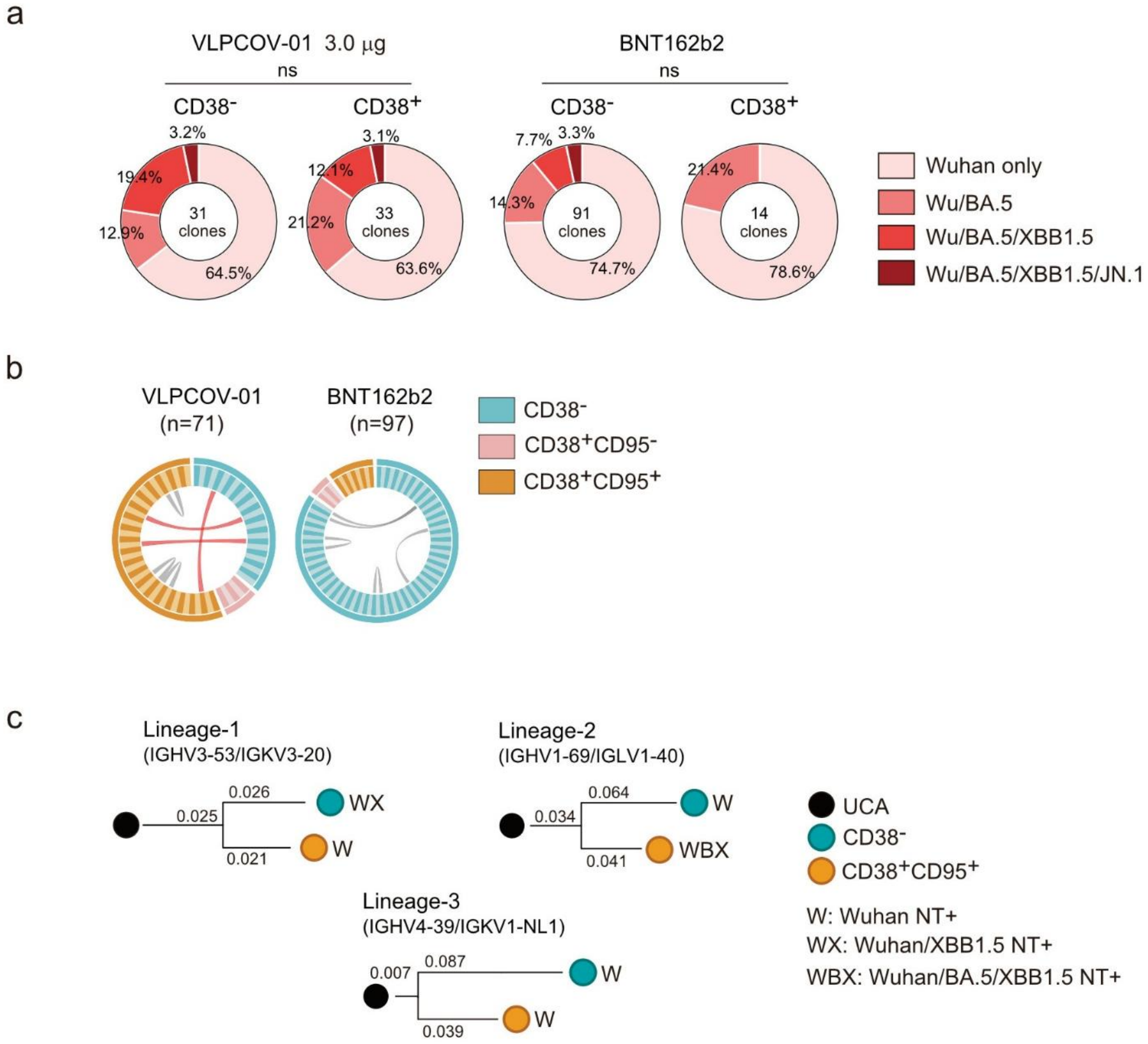
CD38⁺ and CD38⁻ B_mem_ cells can share clonal origins. **a** Comparison of the neutralization breadth of antibodies derived from CD38⁻ and CD38⁺ B_mem_ cells against pseudotyped viruses with the spike proteins of the ancestral Wuhan strain and the BA.5, XBB.1.5 and JN.1 variants of SARS-CoV-2 in each vaccine group. **b** Clonal relationships among single B cells from the three indicated B_mem_-cell subsets, determined based on heavy-chain complementarity-determining region 3 (H-CDR3) nucleotide sequences. Each segment represents an individual BCR sequence, and ribbons connect clonally related BCRs. Clonal relationships between CD38⁻ and CD38⁺ B_mem_-cell subsets are highlighted in red. The numbers in parentheses indicate the total numbers of clones analyzed in each vaccine group. **c** Phylogenetic trees of three clonal lineages shared between the CD38⁻ and CD38⁺CD95⁺ B_mem_-cell subsets. Blue and orange circles represent individual clones derived from CD38⁻ and CD38⁺CD95⁺ B_mem_ cells, respectively. Black circles indicate the inferred unmutated common ancestors (UCAs) of the respective lineages. Numbers along the branches indicate nucleotide mutation frequencies in the heavy- and light-chain V genes. Letters next to each clone indicate its neutralization profile against the indicated SARS-CoV-2 variants. Statistical analyses were performed using Pearson’s chi-square test (**a**) two-sided Mann–Whitney U tests (**b**). ns, not significant. Source data are provided as a Source Data file.

### PC-like CD38⁺CD95⁺ B_mem_ cells rapidly secrete antibodies in response to cytokines

CD38⁺CD95⁺ B_mem_ cells retain phenotypic and BCR features of conventional B_mem_ cells while expressing a partial plasma-cell transcriptional program. We therefore asked whether this state confers enhanced capacity for rapid differentiation into PCs. Total IgG⁺ B_mem_ cells were separated into four populations according to CD38 and CD95 expression and cultured with defined cytokine mixtures (Fig. 6a). CD27^high^CD38^high^ plasmablasts and CD11c⁺CD19^high^ B_mem_ cells were included as reference populations. The latter represent an activated, T-bet⁺ effector-like B_mem_ subset with strong responsiveness to multiple stimuli *in vitro*^21^. We used two cytokine conditions. The first contained IL-2, IL-6, IL-10, and BAFF cytokines that can be produced by multiple cell types and do not require cognate T-cell interactions; we therefore refer to this condition as non-cognate cytokine stimulation. The second additionally contained IL-4 and IL-21, representing B-cell-stimulatory cytokines commonly produced by helper T cells. Non-cognate cytokine stimulation induced rapid and robust antibody secretion from CD38⁺CD95⁺ B_mem_ cells by day 4, exceeding that observed in the other B_mem_-cell populations, including CD11c⁺CD19^high^ B_mem_ cells (Fig. 6b). In the absence of cytokine stimulation, antibody production by all B_mem_-cell populations remained below the assay detection limit (0.37 ng/ml), demonstrating that antibody secretion was stimulus dependent. Addition of IL-4 and IL-21 enhanced antibody production by several B_mem_-cell subsets but did not further increase secretion by CD38⁺CD95⁺ B_mem_ cells (Fig. 6b). Thus, CD38⁺CD95⁺ B_mem_ cells are selectively poised to acquire antibody-secreting function in response to a relatively limited cytokine stimulus. Together with their expression of Blimp-1 and other components of the PC transcriptional program, these functional properties support the designation of CD38⁺CD95⁺ cells as a PC-like B_mem_ state with enhanced plasma-cell differentiation potential.

**Fig. 6:**
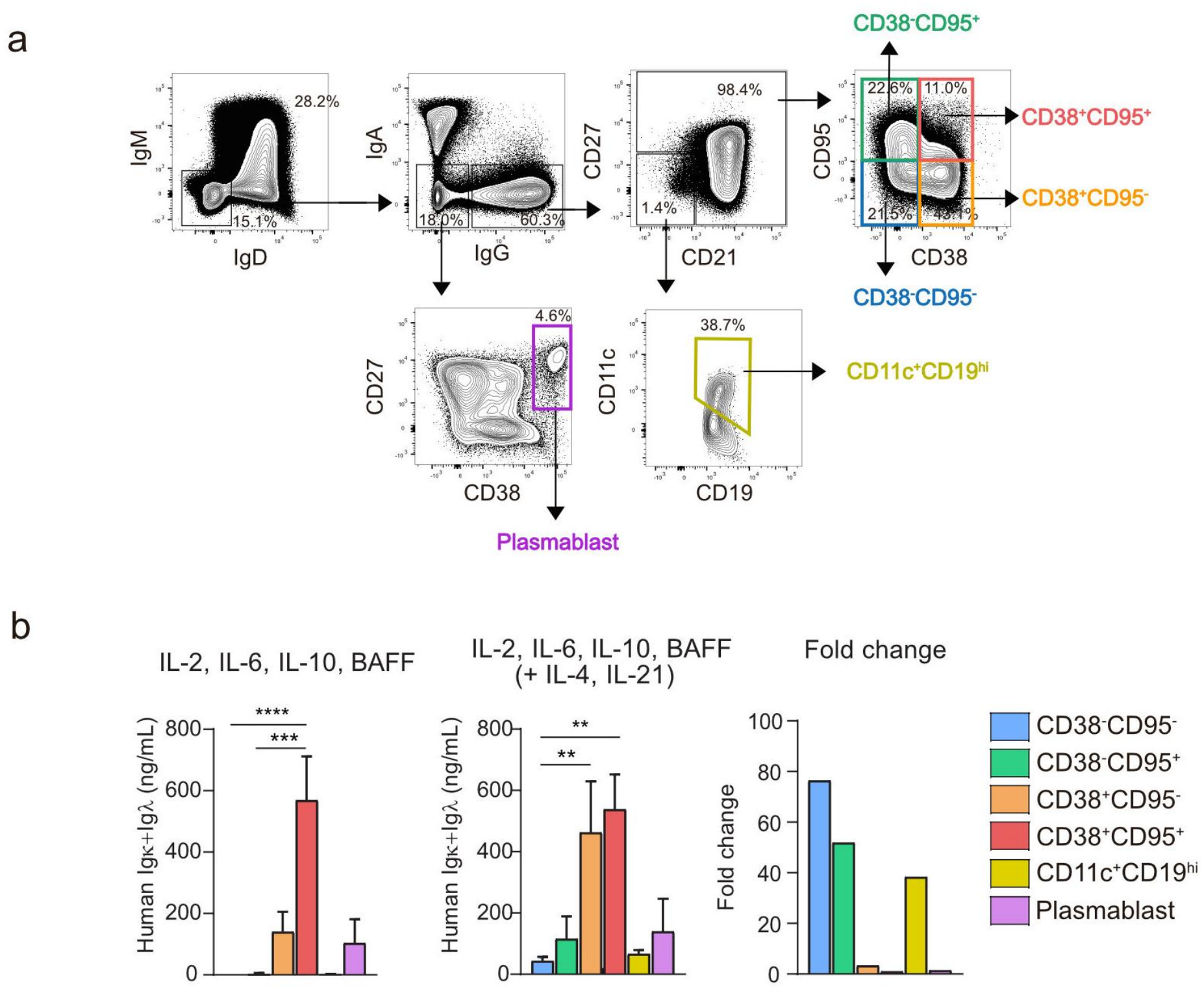
CD38⁺CD95⁺ B_mem_ cells rapidly acquire antibody-secreting function following non-cognate cytokine stimulation. **a** Representative FACS plots showing the gating strategy used to sort naïve, plasmablasts, IgG⁺CD11c⁺CD19^hi^ B_mem_ cells and four IgG⁺ B_mem_-cell subsets defined by CD38 and CD95 expression. **b** Total human immunoglobulin (Igκ + Igλ) concentrations in culture supernatants of the indicated B cell populations stimulated with IL-2, IL-6, IL-10 and BAFF in the absence (left) or presence (middle) of IL-4 and IL-21. Culture supernatants were collected on day 4 of culture (n = 7). Fold changes in immunoglobulin production upon the addition of IL-4 and IL-21 are shown (right). Statistical analyses were performed using the Kruskal–Wallis test followed by Dunn’s multiple comparisons test (**b**). **P < 0.01, ***P < 0.001, ****P < 0.0001. Source data are provided as a Source Data file.

## Discussion

In this study, we identify a circulating PC-like state within the human B_mem_-cell compartment that is associated with durable antibody responses following vaccination. Among 14 distinct B_mem_-cell populations which cover the previously defined B_mem_ subsets, CD38⁺CD95⁺ B_mem_ cells showed the strongest and most selective association with subsequent antibody persistence. Integrated phenotypic, transcriptomic, BCR repertoire, and functional analyses further revealed that these cells retain mature B_mem_-cell identity while partially engaging a PC differentiation program and acquiring an enhanced capacity for rapid antibody secretion. These findings reveal a previously unrecognized B_mem_-cell state that may exist at the interface between memory maintenance and PC differentiation at the steady state, and that provides a candidate cellular correlate of durable antibody responses.

The preferential induction of CD38⁺CD95⁺ B_mem_ cells following saRNA booster provides a potential cellular link to the superior antibody durability observed in this platform. Of note, the phenotypically similar CD38⁺CD95⁺ B_mem_ cells detected after conventional mRNA booster also showed a positive correlation with the subsequent antibody durability for up to 1 year^25^, suggesting that the CD38⁺CD95⁺ B_mem_ cell subset is relevant to antibody durability beyond saRNA vaccine. Replicating vaccine platforms, including live-attenuated vaccines, have long been associated with durable antibody responses, suggesting that prolonged antigen availability can favor their persistence. Consistent with this concept, saRNA enables extended antigen expression and can induce more sustained antibody responses than conventional mRNA vaccination^26,27^. Prolonged antigen availability may sustain GC reactions, as demonstrated in animal models using continuous antigen-delivery systems^28^, thereby altering the balance of B-cell differentiation states generated over time. CD38⁺CD95⁺ B_mem_ cells exhibited features consistent with recent activation, including CD71, CD95, and Ki-67 expression, and transcriptional similarity to selected GC light-zone states. These observations raise the possibility that prolonged antigen expression after saRNA vaccination promotes the generation or persistence of this PC-like B_mem_ state through sustained GC activity. saRNA vaccination may additionally alter innate cytokine or antigen-presenting-cell states, which could in turn influence Tfh–GC B-cell differentiation. These mechanisms were not directly examined here and will require further investigation.

B cells with phenotypic intermediates between conventional B_mem_ cells and plasmablasts, including lower CD38 and Blimp-1 expression than plasmablasts, have previously been proposed as potential PC precursors among GC in tissues and following *in vitro* stimulation of human naïve B cells with CD40L and cytokines^9,10^. Our findings extend these observations by linking such a state to vaccine-induced B_mem_ cells in blood and by demonstrating an enhanced functional capacity for rapid antibody secretion following cytokine stimulation. However, because we did not directly trace CD38⁺CD95⁺ B_mem_ cells into LLPCs, we cannot establish that these circulating B_mem_ cells are *bone fide* precursors of LLPCs. We therefore use the term PC-like B_mem_ cells to describe their combined transcriptional, phenotypic, and functional properties. The comparable levels of somatic hypermutation and observed clonal overlap between CD38⁺ and CD38⁻ B_mem_ cells further suggest that the PC-like state does not arise through a completely separate developmental pathway. Instead, CD38⁺ and CD38⁻ B_mem_ cells can emerge from shared clonal precursors and subsequently acquire distinct differentiation states. Given the participants’ complex vaccination histories and the analysis at a single time point, however, the present BCR repertoire data do not provide sufficient temporal resolution to determine precisely when or where these states diverge.

mRNA vaccination induces robust GC responses that can persist for more than six months^29,30^, theoretically enabling continuous supply of B_mem_ and PC precursors. Nevertheless, a recent clinical study reported limited representation of vaccine-specific LLPCs in the bone marrow after mRNA vaccination^31^, suggesting that persistent GC activity does not necessarily translate into efficient establishment of the LLPC compartment. LLPC development requires to pass through several checkpoints at multiple stages, including GC selection, acquisition of PC differentiation potential, bone marrow homing, and maturation and survival. In this context, enrichment of PC-like B_mem_ cells following saRNA vaccination raises the possibility that differences between RNA vaccine platforms emerge at or before the generation of PC-competent B-cell states. CD38⁺CD95⁺ B_mem_ cells may therefore represent a circulating correlate of GC activity that generates cells with enhanced PC potential. The absence of a detectable association in older participants may reflect limited statistical power or age-associated alterations in the relationship between GC output, circulating PC-like B_mem_ cells, and establishment of the LLPC compartment.

Our findings also have potential translational implications. LLPCs reside predominantly in the bone marrow and therefore cannot be routinely monitored in clinical studies. Durable antibody responses are largely evaluated through longitudinal measurements of serum antibody titers, which require extended follow-up. A circulating B_mem_-cell state associated with subsequent antibody persistence could provide an earlier and more accessible biomarker of vaccine-induced antibody durability. If validated in larger cohorts and across vaccine platforms, CD38⁺CD95⁺ B_mem_ cells could facilitate comparative evaluation of emerging vaccine technologies and inform strategies designed to promote long-lasting humoral immunity.

Several limitations should be considered. First, the cohort size was limited, reflecting the phase 1 nature of the clinical study, and the association between CD38⁺CD95⁺ B_mem_ cells and antibody durability will require validation in independent and larger cohorts. Second, VLPCOV-01 and BNT162b2 encode different antigen formats (RBD versus full-length spike); therefore, we cannot completely rule out the possibility that antigen composition contributes to the observed differences between vaccine groups, although comparable induction of RBD-binding B_mem_ cells reduces the likelihood of this. Third, B_mem_ cells were profiled in depth at a single post-vaccination time point, limiting the resolution to reconstruct the temporal trajectories of the CD38⁺CD95⁺ state. Finally, although CD38⁺CD95⁺ B_mem_ cells exhibit a plasma-cell transcriptional program and enhanced antibody-secreting capacity *in vitro*, their direct contribution to the LLPC compartment remains to be established. In conclusion, our study identifies CD38⁺CD95⁺ B_mem_ cells as PC-like memory B-cell state associated with subsequent antibody persistence. The preferential induction of this population by saRNA vaccination indicates that RNA vaccine platforms can differ not only in the magnitude of the B_mem_-cell response but also in the differentiation states they establish.

## Methods

### Study design

Peripheral blood mononuclear cells (PBMCs) obtained in the phase 1 study of a single booster dose of VLPCOV-01 (jRCT2051210164) were cryopreserved at −135 °C until analysis. Healthy Japanese adults aged 18–55 years or ≥65 years who had completed two doses of BNT162b2 6–12 months previously were recruited as described previously^13^. The study protocol was reviewed and approved by the institutional review boards of Medical Corporation Heishinkai OPHAC Hospital (#1132PB), the National Institutes of Biomedical Innovation, Health and Nutrition (#279-03), and the National Institute of Infectious Diseases, Japan Institute for Health Security (JIHS-S-005373-00).

### Electrochemiluminescence immunoassay for nucleocapsid antibodies

Anti-nucleocapsid IgG antibodies were measured using the ARCHITECT SARS-CoV-2 IgG assay on an ARCHITECT i2000SR immunoassay analyzer (Abbott) according to the manufacturer’s instructions. Serum samples with an index value (S/C) of <1.4 were classified as seronegative.

### Flow cytometry

Antigen probes were prepared for memory B-cell analysis as described previously^32,33^. Biotinylated ancestral spike, ancestral RBD, BA.5 RBD, XBB.1.5 RBD and JN.1 RBD were conjugated to streptavidin-allophycocyanin (APC; Invitrogen, #17-4317-82), streptavidin-PerCP-Cy5.5 (BD Biosciences, #551419), streptavidin-BUV661 (BD Biosciences, #612979), streptavidin-BV786 (BD Biosciences, #563858) and streptavidin-phycoerythrin (PE; Invitrogen, #12-4317-87), respectively, at a 3:1 molar ratio and incubated overnight at 4 °C, followed by addition of 10 μM biotin (Tokyo Chemical Industry, #58-85-5). PBMCs were thawed at 37 °C, immediately washed with PBS and incubated with the spike/RBD probes and streptavidin-BV510 (BioLegend, #405234) as a decoy in B-cell staining buffer (BSB) for 30 min at room temperature. BSB consisted of DMEM supplemented with 10% heat-inactivated FBS (Hyclone), penicillin/streptomycin (100 U/ml; Thermo Fisher Scientific), 55 μM 2-mercaptoethanol and 10 μM biotin. Cells were then stained for 30 min at room temperature with fluorochrome-conjugated antibodies against surface antigens [CD2-BV510 (RPA-2.10, BioLegend), CD4-BV510 (RPA-T4, BioLegend), CD10-BV510 (HI10a, BioLegend), CD14-BV510 (M5E2, BioLegend), CD19-BUV395 (HIB19, BD Biosciences), IgA-FITC (polyclonal rabbit F(ab′)2, Dako), IgD-BUV496 (IA6-2, BD Biosciences), IgG-BV421 (G18-145, BD Biosciences), IgM-BUV563 (UCH-B1, BD Biosciences), CD73-R718 (AD2, BD Biosciences), CD95-APC/Cy7 (DX2, BioLegend), CD27-BV605 (O323, BD Biosciences), CD38-BV650 (HB-7, BioLegend), CD71-BV750 (M-A712, BD Biosciences), CD45RB-Alexa Fluor 594 (MEM-55, BioLegend), CD11c-BUV615 (3.9, BD Biosciences), CD21-BUV737 (B-ly4, BD Biosciences) and CD62L-BUV805 (SK11, BD Biosciences)], together with Live/Dead Yellow (Invitrogen, L34968), 10 μM biotin and Brilliant Stain Buffer Plus. After washing, cells were resuspended in B-cell medium (BCM), consisting of RPMI-1640 supplemented with 10% heat-inactivated FBS (Hyclone), 1 mM sodium pyruvate (Thermo Fisher Scientific), 10 mM HEPES (Thermo Fisher Scientific), 1% minimum essential medium non-essential amino acids (Thermo Fisher Scientific), penicillin/streptomycin (100 U/ml; Thermo Fisher Scientific) and 55 μM 2-mercaptoethanol, and analyzed or sorted using a FACSymphony S6 (BD Biosciences). Data were analyzed using FlowJo (BD Biosciences). For intracellular staining, cells were first stained for surface markers and antigen probes as described above, fixed and permeabilized using the True-Nuclear Transcription Factor Buffer Set (BioLegend) according to the manufacturer’s instructions, and then stained with antibodies against Blimp-1 (6D3, BD Biosciences) and Ki-67 (B56, BD Biosciences).

### FlowSOM-based clustering

Following data preprocessing, unsupervised clustering of flow cytometry data was performed using FlowSOM, which combines a self-organizing map (SOM) algorithm with hierarchical consensus metaclustering to identify phenotypically distinct cell populations. RBD-binding IgG⁺ B cells from all vaccine groups were concatenated with total IgG⁺ B cells and plasmablasts as reference populations. A total of 16 parameters, comprising 14 surface markers and forward- and side-scatter area (FSC-A and SSC-A), were used as input features for clustering. The SOM was constructed using a 10 × 10 grid, yielding 100 nodes, which were subsequently grouped into 8 metaclusters by hierarchical consensus metaclustering. The resulting metaclusters were visualized by UMAP and annotated based on their phenotypic profiles.

### Bulk RNA-seq analysis

PBMCs were sorted on a FACSymphony S6 cell sorter (BD Biosciences) into naïve B cells, CD38⁻ B_mem_ cells, CD38⁺CD95⁻ B_mem_ cells, CD38⁺CD95⁺ B_mem_ cells and plasmablasts. Each sorted population was immediately lysed in TRIzol Reagent and submitted to KOTAI Biotechnologies for RNA purification and bulk RNA sequencing. Total RNA was purified using the miRNeasy Micro Kit (QIAGEN). Sequencing libraries were prepared using SMART-Seq mRNA HT LP (Takara Bio) according to the manufacturer’s instructions and sequenced on a NovaSeq X Plus (Illumina) with 151-bp paired-end reads. Sequencing reads were processed using the nf-core/rnaseq v3.14.0 workflow executed in Nextflow. Reads were aligned to the human reference genome (GRCh38, Ensembl release 113) using STAR v2.7.10a, and gene-level counts and transcripts per million (TPM) values were quantified using RSEM v1.3.1 with the corresponding Ensembl gene annotation. Downstream transcriptomic analyses were performed using the gene-level count matrix, and TRUST4 AIRR-format output files were generated for immunoglobulin repertoire analyses.

### Principal component analysis

Principal component analysis (PCA) was performed in Python using scikit-learn v1.8.0. Gene-level counts were normalized to counts per million (CPM), log2-transformed as log2(CPM + 1), and used as input for PCA.

### Differential expression analysis and volcano plots

Differential expression analyses were performed in Python using PyDESeq2 v0.5.4. Genes with raw counts ≥10 in at least three samples were retained. For pairwise comparisons across sorted B-cell populations, donor-matched structure was modeled using the design formula ∼ donor_id + cell_type. CD38⁺CD95⁺ B_mem_ cells were compared with naïve B cells, CD38⁻ B_mem_ cells, CD38⁺CD95⁻ B_mem_ cells and plasmablasts. Volcano plots show log2 fold change versus −log10 adjusted P value for all tested genes. Differentially expressed genes were defined by an adjusted P value <0.05 and an absolute log2 fold change ≥1.0.

### Reference-based cell-state scoring

To evaluate relationships between the bulk RNA-seq profiles and human B-cell states, published marker genes from the human tonsil cell atlas^23^ were used as reference signatures. Cell-state scores were calculated for each bulk RNA-seq sample using a custom Python implementation of the one-sided singscore method. Briefly, all genes in the normalized expression matrix were ranked in ascending order of expression, with tied values assigned the minimum rank. Fine-state marker genes from the HCATonsil glossary were mapped to the bulk RNA-seq matrix. For each signature, the one-sided singscore was calculated as the mean rank of mapped signature genes, normalized to the theoretical minimum and maximum mean ranks of a gene set of the same size within the full ranked background, and centered by subtracting 0.5. For the 46-column heatmap, scores were calculated for each individual bulk RNA-seq sample, and row-wise z scores were computed across the 45 samples and truncated at ± 2 for visualization. Rows were grouped according to coarse HCATonsil classes (naïve, memory, germinal center B cell and plasma cell).

### Immunoglobulin heavy-chain repertoire analysis from bulk RNA-seq

Immunoglobulin heavy-chain repertoire information was reconstructed from bulk RNA-seq data using TRUST4 v1.1.8-r614, and downstream analyses were performed using AIRR-format output files. Analyses were restricted to productive IGH rearrangements. For clone-aware analyses, rows with ambiguous V- or J-gene assignments were excluded. Clones were defined by exact matching of the normalized IGHV gene, CDR3 nucleotide sequence and normalized IGHJ gene. IGHV calls were collapsed to gene level by removing allele and suffix variants, and IGHJ calls were similarly normalized to IGHJ gene names. Clone-aware IGHV usage was calculated as the fraction of defined clones assigned to each normalized IGHV gene within each group-by-cell-type combination. Somatic hypermutation burden was quantified as the number of V-region mismatches obtained by summing mismatch (X) operations in the v_cigar field. Within each group-specific clone, somatic hypermutation values were summarized as consensus_count-weighted means across member sequences.

### Single B cell culture

Single B cells were sorted into 96-well plates seeded with MS40L^Low^ feeder cells in BCM containing human IL-2, IL-4, IL-21, and BAFF and cultured as described previously^34,35,36^. Plates were incubated at 37 °C in a humidified 5% CO_2_ atmosphere for 24 days, with half of the medium replaced every 2–3 days. Harvested supernatants containing secreted monoclonal antibodies were used for binding and neutralization assays, and expanded B cells were processed for RNA extraction and BCR sequencing.

### ELISA

Harvested supernatants from single B-cell cultures were examined for immunoglobulin production as described previously^34,35,36^. Briefly, 384-well MaxiSorp plates (Nunc) were coated with goat anti-human Fab (Sigma-Aldrich) in PBS overnight at 4 °C. After washing with 0.05% Tween-20/PBS, plates were blocked with 1% bovine serum albumin (BSA) in PBS for 2 h at room temperature. Culture supernatants were added at a 1:100 dilution in PBS containing 1% BSA and 0.05% Tween-20 and incubated for 2 h at room temperature. After washing, goat anti-human IgG-HRP (SouthernBiotech, 2040-05), diluted 1:5,000 in Can Get Signal solution 2 (TOYOBO), was added for 1 h at room temperature. OPD substrate (Sigma-Aldrich) was then added, the reaction was stopped with 2 N HCl, and absorbance at 490 nm was measured using an Epoch 2 microplate reader (BioTek). Supernatants containing >10 ng/ml IgG were defined as IgG-positive and used in subsequent assays.

### BCR sequence analyses from single B-cell culture

Total RNA was extracted from expanded B cells, cDNA was synthesized, and V(D)J genes were analyzed as described previously^34,35,36^. Briefly, RNA was extracted using the Quick-RNA 96 Kit (Zymo Research), and cDNA was synthesized using SuperScript VILO enzyme (Thermo Fisher Scientific). V(D)J genes of BCR heavy and light chains were amplified using Q5 High-Fidelity 2X Master Mix (NEB). PCR products were purified by electrophoresis followed by cleanup using a PCR/Gel Clean Up Kit (Promega) and subjected to Sanger sequencing by Azenta using sequencing primers. BCR sequences were analyzed using IMGT/V-QUEST and Cloanalyst. Circos plots were generated using Circa (OMGenomics), and phylogenetic trees were visualized using TreeViewer.

### Neutralization assay

Neutralizing activity in culture supernatants was measured using pseudotyped VSVs prepared as described previously^34,37^. Luciferase-encoding pseudotyped VSVs expressing spike proteins derived from SARS-CoV-2 ancestral (WK-521, EPI_ISL_408667), BA.5 (TY41-702, EPI_ISL_13512581), XBB.1.5 (ancestral spike with T19I, L24S, del25/27, V83A, G142D, del144, H146Q, Q183E, V213E, G252V, G339H, R346T, L368I, S371F, S373P, S375F, T376A, D405N, R408S, K417N, N440K, V445P, G446S, N460K, S477N, T478K, E484A, F486P, F490S, Q498R, N501Y, Y505H, D614G, H655Y, N679K, P681H, N764K, D796Y, Q954H, and N969K mutations), or JN.1 (ancestral spike with T19I, R21T, del24/26, A27S, S50L, del69/70, V127F, G142D, del144, F157S, R158G, del211, L212I, V213G, L216F, H245N, A264D, I332V, G339H, K356T, S371F, S373P, S375F, T376A, R403K, D405N, R408S, K417N, N440K, V445H, G446S, N450D, L452W, L455S, N460K, S477N, T478K, N481K, del483, E484K, F486P, Q498R, N501Y, Y505H, E554K, A570V, D614G, P621S, H655Y, N679K, P681R, N764K, D796Y, S939F, Q954H, N969K, and P1143L mutations) were mixed with culture supernatants diluted fivefold in DMEM (Fujifilm) supplemented with 2% heat-inactivated FBS (Thermo Fisher Scientific) and 100 U/mL penicillin/streptomycin (Thermo Fisher Scientific). After incubation for 1 h, the mixture was inoculated onto VeroE6/TMPRSS2 cells (JCRB1819) for 24 h. After incubation, luciferase activity was measured with Bright-Glo (Promega) and GloMax Navigator Microplate Luminometer (Promega). Half-maximal inhibitory concentrations (IC_50_ values) were calculated using Prism 9 (GraphPad).

### In vitro cytokine stimulation of sorted B cell subsets

Sorted B cell subsets were cultured in BCM at 5,000 cells per well in 96-well V-bottom plates. Cells were stimulated with a non-cognate cytokine mixture containing human IL-2, IL-6, IL-10, and BAFF, either alone or supplemented with IL-4 and IL-21. All cytokines were obtained from PeproTech and used at the following final concentrations: IL-2, 10 ng/mL; IL-4, 10 ng/mL; IL-6, 10 ng/mL; IL-10, 100 ng/mL; IL-21, 10 ng/mL; and BAFF, 10 ng/mL. Cells cultured in BCM without added cytokines served as negative controls. Culture supernatants were collected on day 4, and the concentrations of human Igκ and Igλ were quantified by ELISA using an anti-human Fab antibody (Sigma, I5260) as the capture antibody and HRP-conjugated anti-human Igκ (SouthernBiotech, 9230-05) or anti-human Igλ (SouthernBiotech, 9180-05) antibodies as detection antibodies. When sufficient cell numbers were available, all B cell subsets isolated from the same donor were cultured in parallel.

### Statistical analysis

Numerical data were analyzed and visualized using GraphPad Prism 9 (GraphPad Software). Paired comparisons and matched multiple-group comparisons were performed using the Wilcoxon signed-rank test and Friedman test, respectively. Unpaired comparisons were performed using the Mann–Whitney U test unless otherwise indicated. Dunn’s multiple-comparisons test was used where appropriate following omnibus testing. All statistical tests were two-sided unless otherwise indicated. P < 0.05 was considered statistically significant. Significance thresholds are indicated as *P < 0.05, **P < 0.01, ***P < 0.001, and ****P < 0.0001.

## Acknowledgements

The clinical study was supported by AMED under grant number JP21nf0101627. We thank all members of the Research Center for Vaccine Development at NIID for their support and discussions.

## Funding

Japan Agency for Medical Research and Development JP21nf0101627 (TY, WA, YT)

Japan Agency for Medical Research and Development JP23gm1810004 (YT)

Japan Agency for Medical Research and Development JP243fa627005 (YT)

Japan Agency for Medical Research and Development JP243fa627009 (YT)

Japan Agency for Medical Research and Development JP243fa727002 (YT)

Japan Agency for Medical Research and Development JP22fk0108571 (TO)

Japan Society for the Promotion of Science 24K10265 (TO)

Japan Society for the Promotion of Science 26K02272 (YT)

### Author contributions

Conceptualization: TO, YT

Funding acquisition: TO, TY, WA, YT

Investigation: TO, TT, JKV

Methodology: TO, TT

Project administration: TY, WA, YT

Resources: SM, AN, TN, TM, NS, TY, WA

Supervision: TY, WA, YT

Visualization: TO, TT, KY

Writing – original draft: TO, TT, KY, YT

Writing – review & editing: TO, TT, SM, TM, TY, WA, YT

### Data availability

All unique and stable materials generated in this study are available from the corresponding authors under a material transfer agreement. Gene expression data from human B-cell bulk RNA sequencing are deposited in the DNA Data Bank of Japan (DDBJ); accession numbers are provided prior to publication. Other data supporting the findings of this study are available from the corresponding authors upon reasonable request.

## References

1. Palin, A. C., et al. The persistence of memory: defining, engineering, and measuring vaccine durability. Nat Immunol 23, 1665–1668 10.1038/s41590-022-01359-z (2022).

2. Pollard, A. J. & Bijker, E. M. A guide to vaccinology: from basic principles to new developments. Nat Rev Immunol 21, 83–100 10.1038/s41577-020-00479-7 (2021).

3. Pulendran, B. & Ahmed, R. Translating innate immunity into immunological memory: implications for vaccine development. Cell 124, 849–863 10.1016/j.cell.2006.02.019 (2006).

4. Barouch, D. H. Covid-19 Vaccines - Immunity, Variants, Boosters. N Engl J Med 387, 1011–1020 10.1056/NEJMra2206573 (2022).

5. Levin, E. G., et al. Waning Immune Humoral Response to BNT162b2 Covid-19 Vaccine over 6 Months. N Engl J Med 385, e84 10.1056/NEJMoa2114583 (2021).

6. Thomas, S. J., et al. Safety and Efficacy of the BNT162b2 mRNA Covid-19 Vaccine through 6 Months. N Engl J Med 385, 1761–1773 10.1056/NEJMoa2110345 (2021).

7. Akkaya, M., Kwak, K. & Pierce, S. K. B cell memory: building two walls of protection against pathogens. Nat Rev Immunol 20, 229–238 10.1038/s41577-019-0244-2 (2020).

8. Laidlaw, B. J. & Ellebedy, A. H. The germinal centre B cell response to SARS-CoV-2. Nat Rev Immunol 22, 7–18 10.1038/s41577-021-00657-1 (2022).

9. Holmes, A. B., et al. Single-cell analysis of germinal-center B cells informs on lymphoma cell of origin and outcome. J Exp Med 217, 10.1084/jem.20200483 (2020).

10. Verstegen, N. J. M., et al. Single-cell analysis reveals dynamics of human B cell differentiation and identifies novel B and antibody-secreting cell intermediates. Elife 12, 10.7554/eLife.83578 (2023).

11. Ise, W., et al. KLF2 expression in IgG plasma cells at their induction site regulates the migration program. J Exp Med 222, 10.1084/jem.20241019 (2025).

12. Aboshi, M., et al. Safety and immunogenicity of VLPCOV-02, a SARS-CoV-2 self-amplifying RNA vaccine with a modified base, 5-methylcytosine. iScience 27, 108964 10.1016/j.isci.2024.108964 (2024).

13. Akahata, W., et al. Safety and immunogenicity of SARS-CoV-2 self-amplifying RNA vaccine expressing an anchored RBD: A randomized, observer-blind phase 1 study. Cell Rep Med 4, 101134 10.1016/j.xcrm.2023.101134 (2023).

14. Komori, M., et al. saRNA vaccine expressing membrane-anchored RBD elicits broad and durable immunity against SARS-CoV-2 variants of concern. Nat Commun 14, 2810 10.1038/s41467-023-38457-x (2023).

15. Oda, Y., et al. Persistence of immune responses of a self-amplifying RNA COVID-19 vaccine (ARCT-154) versus BNT162b2. Lancet Infect Dis 24, 341–343 10.1016/S1473-3099(24)00060-4 (2024).

16. Oda, Y., et al. Immunogenicity and safety of a booster dose of a self-amplifying RNA COVID-19 vaccine (ARCT-154) versus BNT162b2 mRNA COVID-19 vaccine: a double-blind, multicentre, randomised, controlled, phase 3, non-inferiority trial. Lancet Infect Dis 24, 351–360 10.1016/S1473-3099(23)00650-3 (2024).

17. Pollock, K. M., et al. Safety and immunogenicity of a self-amplifying RNA vaccine against COVID-19: COVAC1, a phase I, dose-ranging trial. EClinicalMedicine 44, 101262 10.1016/j.eclinm.2021.101262 (2022).

18. Silva-Pilipich, N., Beloki, U., Salaberry, L. & Smerdou, C. Self-Amplifying RNA: A Second Revolution of mRNA Vaccines against COVID-19. Vaccines (Basel) 12, 10.3390/vaccines12030318 (2024).

19. Walsh, E. E., et al. Safety and Immunogenicity of Two RNA-Based Covid-19 Vaccine Candidates. N Engl J Med 383, 2439–2450 10.1056/NEJMoa2027906 (2020).

20. Claireaux, M., et al. Deep profiling of B cells responding to various pathogens uncovers compartments in IgG memory B cell and antibody-secreting lineages. Sci Adv 11, eado1331 10.1126/sciadv.ado1331 (2025).

21. Glass, D. R., et al. An Integrated Multi-omic Single-Cell Atlas of Human B Cell Identity. Immunity 53, 217–232 e215 10.1016/j.immuni.2020.06.013 (2020).

22. Weisel, N. M., et al. Surface phenotypes of naive and memory B cells in mouse and human tissues. Nat Immunol 23, 135–145 10.1038/s41590-021-01078-x (2022).

23. Massoni-Badosa, R., et al. An atlas of cells in the human tonsil. Immunity 57, 379–399 e318 10.1016/j.immuni.2024.01.006 (2024).

24. Shaffer, A. L., et al. Blimp-1 orchestrates plasma cell differentiation by extinguishing the mature B cell gene expression program. Immunity 17, 51–62 10.1016/s1074-7613(02)00335-7 (2002).

25. Isogawa, M., et al. Antibody durability is influenced by interleukin-2 production by undifferentiated memory T helper cells and extensive B cell clonal expansion. Cell Rep 44, 115934 10.1016/j.celrep.2025.115934 (2025).

26. Geall, A. J., et al. Nonviral delivery of self-amplifying RNA vaccines. Proc Natl Acad Sci U S A 109, 14604–14609 10.1073/pnas.1209367109 (2012).

27. Vogel, A. B., et al. Self-Amplifying RNA Vaccines Give Equivalent Protection against Influenza to mRNA Vaccines but at Much Lower Doses. Mol Ther 26, 446–455 10.1016/j.ymthe.2017.11.017 (2018).

28. Cirelli, K. M., et al. Slow Delivery Immunization Enhances HIV Neutralizing Antibody and Germinal Center Responses via Modulation of Immunodominance. Cell 177, 1153–1171 e1128 10.1016/j.cell.2019.04.012 (2019).

29. Kim, W., et al. Germinal centre-driven maturation of B cell response to mRNA vaccination. Nature 604, 141–145 10.1038/s41586-022-04527-1 (2022).

30. Mudd, P. A., et al. SARS-CoV-2 mRNA vaccination elicits a robust and persistent T follicular helper cell response in humans. Cell 185, 603–613 e615 10.1016/j.cell.2021.12.026 (2022).

31. Nguyen, D. C., et al. SARS-CoV-2-specific plasma cells are not durably established in the bone marrow long-lived compartment after mRNA vaccination. Nat Med 31, 235–244 10.1038/s41591-024-03278-y (2025).

32. Kotaki, R., et al. SARS-CoV-2 Omicron-neutralizing memory B cells are elicited by two doses of BNT162b2 mRNA vaccine. Sci Immunol 7, eabn8590 10.1126/sciimmunol.abn8590 (2022).

33. Onodera, T., et al. CD62L expression marks SARS-CoV-2 memory B cell subset with preference for neutralizing epitopes. Sci Adv 9, eadf0661 10.1126/sciadv.adf0661 (2023).

34. Kotaki, R., et al. Repeated Omicron exposures redirect SARS-CoV-2-specific memory B cell evolution toward the latest variants. Sci Transl Med 16, eadp9927 10.1126/scitranslmed.adp9927 (2024).

35. McCarthy, K. R., et al. Memory B Cells that Cross-React with Group 1 and Group 2 Influenza A Viruses Are Abundant in Adult Human Repertoires. Immunity 48, 174–184 e179 10.1016/j.immuni.2017.12.009 (2018).

36. Moriyama, S., et al. Structural delineation and computational design of SARS-CoV-2-neutralizing antibodies against Omicron subvariants. Nat Commun 14, 4198 10.1038/s41467-023-39890-8 (2023).

37. Tani, H., et al. Evaluation of SARS-CoV-2 neutralizing antibodies using a vesicular stomatitis virus possessing SARS-CoV-2 spike protein. Virol J 18, 16 10.1186/s12985-021-01490-7 (2021).

