## Supplemental Figs for "Self-amplifying RNA vaccination expands plasma cell-like memory B cells associated with durable antibody responses"

### Supplementary Fig. 1

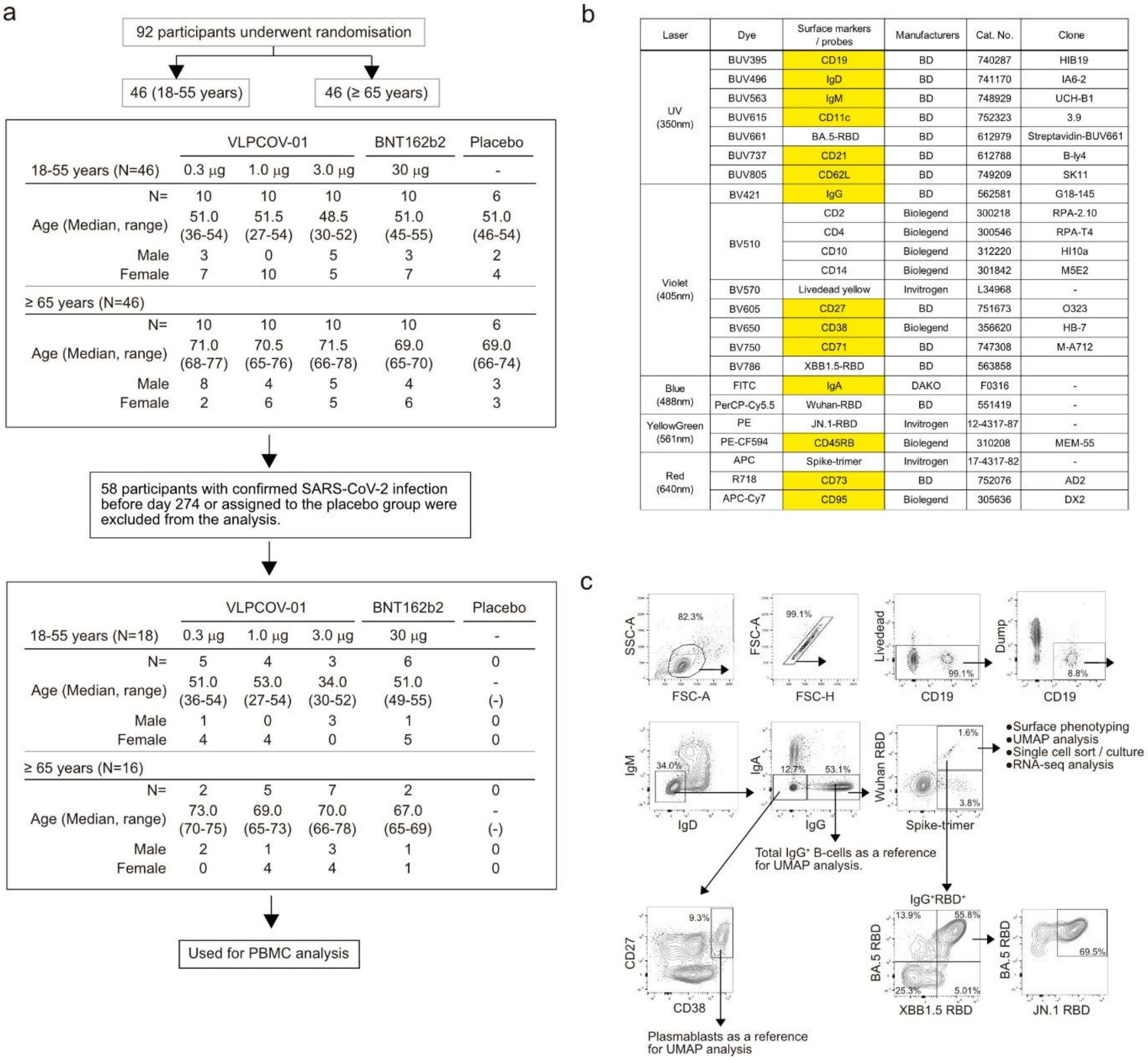



| | VLPCOV-01 | | | BNT162b2 | Placebo |
|---|---|---|---|---|---|
| 18-55 years (N=46) | 0.3 μg | 1.0 μg | 3.0 μg | 30 μg | - |
| N= | 10 | 10 | 10 | 10 | 6 |
| Age (Median, range) | 51.0 (36-54) | 51.5 (27-54) | 48.5 (30-52) | 51.0 (45-55) | 51.0 (46-54) |
| Male | 3 | 0 | 5 | 3 | 2 |
| Female | 7 | 10 | 5 | 7 | 4 |
| ≥ 65 years (N=46) | | | | | |
| N= | 10 | 10 | 10 | 10 | 6 |
| Age (Median, range) | 71.0 (68-77) | 70.5 (65-76) | 71.5 (66-78) | 69.0 (65-70) | 69.0 (66-74) |
| Male | 8 | 4 | 5 | 4 | 3 |
| Female | 2 | 6 | 5 | 6 | 3 |



| | VLPCOV-01 | | | BNT162b2 | Placebo |
|---|---|---|---|---|---|
| 18-55 years (N=18) | 0.3 μg | 1.0 μg | 3.0 μg | 30 μg | - |
| N= | 5 | 4 | 3 | 6 | 0 |
| Age (Median, range) | 51.0 (36-54) | 53.0 (27-54) | 34.0 (30-52) | 51.0 (49-55) | - (-) |
| Male | 1 | 0 | 3 | 1 | 0 |
| Female | 4 | 4 | 0 | 5 | 0 |
| ≥ 65 years (N=16) | | | | | |
| N= | 2 | 5 | 7 | 2 | 0 |
| Age (Median, range) | 73.0 (70-75) | 69.0 (65-73) | 70.0 (66-78) | 67.0 (65-69) | - (-) |
| Male | 2 | 1 | 3 | 1 | 0 |
| Female | 0 | 4 | 4 | 1 | 0 |



| Laser | Dye | Surface markers / probes | Manufacturers | Cat. No. | Clone |
|---|---|---|---|---|---|
| UV (350nm) | BUV395 | CD19 | BD | 740287 | HIB19 |
| | BUV496 | IgD | BD | 741170 | IA6-2 |
| | BUV563 | IgM | BD | 748929 | UCH-B1 |
| | BUV615 | CD11c | BD | 752323 | 3.9 |
| | BUV661 | BA.5-RBD | BD | 612979 | Streptavidin-BUV661 |
| | BUV737 | CD21 | BD | 612788 | B-ly4 |
| | BUV805 | CD62L | BD | 749209 | SK11 |
| Violet (405nm) | BV421 | IgG | BD | 562581 | G18-145 |
| | BV510 | CD2 | Biolegend | 300218 | RPA-2.10 |
| | | CD4 | Biolegend | 300546 | RPA-T4 |
| | | CD10 | Biolegend | 312220 | HI10a |
| | | CD14 | Biolegend | 301842 | M5E2 |
| | BV570 | Livedead yellow | Invitrogen | L34968 | - |
| | BV605 | CD27 | BD | 751673 | O323 |
| | BV650 | CD38 | Biolegend | 356620 | HB-7 |
| | BV750 | CD71 | BD | 747308 | M-A712 |
| | BV786 | XBB1.5-RBD | BD | 563858 | |
| Blue (488nm) | FITC | IgA | DAKO | F0316 | - |
| | PerCP-Cy5.5 | Wuhan-RBD | BD | 551419 | - |
| YellowGreen (561nm) | PE | JN.1-RBD | Invitrogen | 12-4317-87 | - |
| | PE-CF594 | CD45RB | Biolegend | 310208 | MEM-55 |
| Red (640nm) | APC | Spike-trimer | Invitrogen | 17-4317-82 | - |
| | R718 | CD73 | BD | 752076 | AD2 |
| | APC-Cy7 | CD95 | Biolegend | 305636 | DX2 |



**Supplementary Fig. 1: Study population and flow cytometric analysis of RBD-binding $IgG^+$ $B_{mem}$ cells**. **a** Flow diagram of participant selection and demographic characteristics of the participants at enrollment and after exclusion of participants from the analysis. **b** List of antibodies and probes used for high-dimensional flow cytometry. Markers used for uniform manifold approximation and projection (UMAP) analysis and FlowSOM clustering are highlighted in yellow. **c** Representative flow cytometry plots showing the gating strategy for the analysis and sorting of RBD-binding $IgG^+$ $B_{mem}$ cells, assessment of their cross-reactivity with

RBDs from SARS-CoV-2 variants, and identification of total $IgG^+$ B cells and plasmablasts used as reference populations for UMAP analysis. The frequencies of gated fractions are shown.

Supplementary Fig. 2

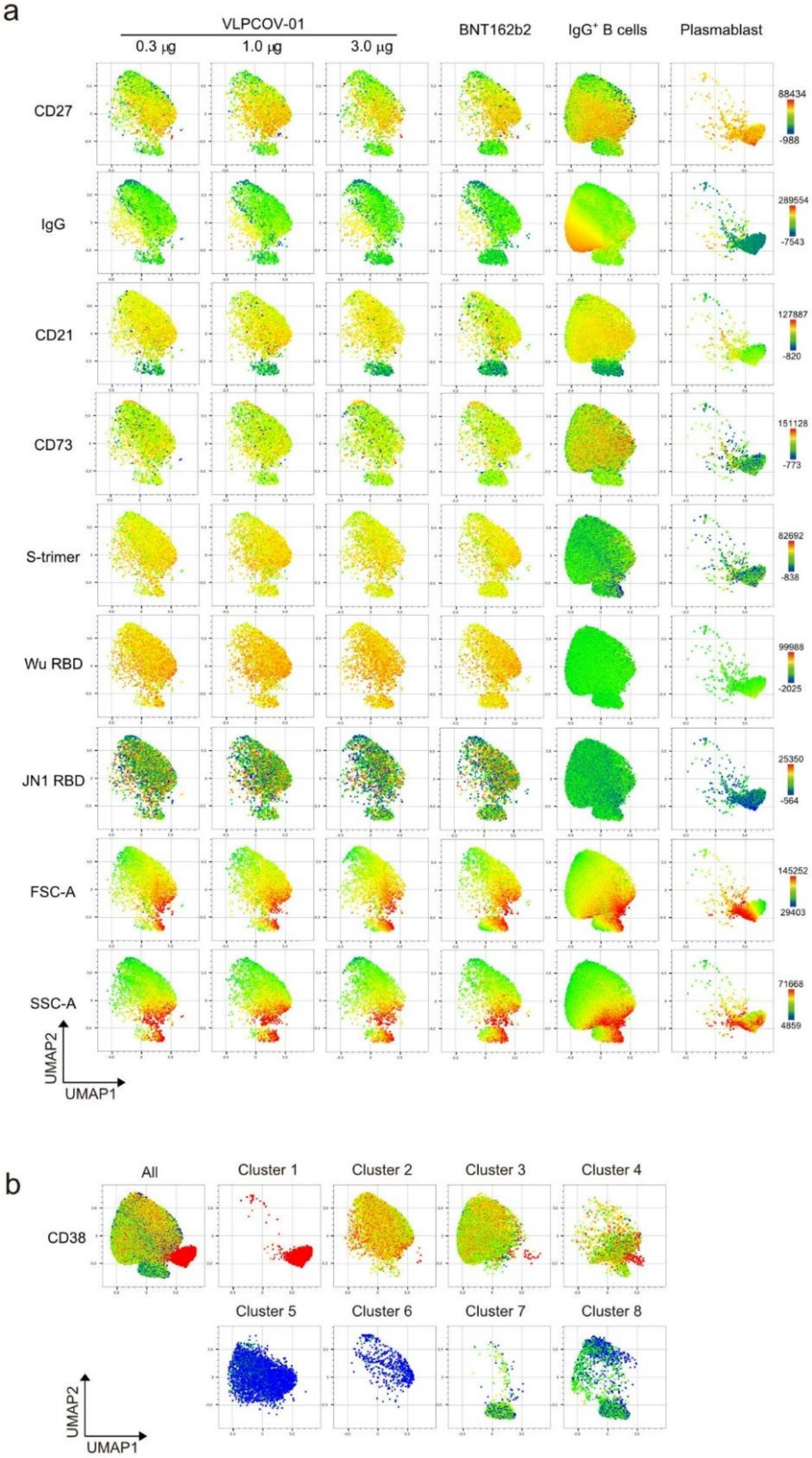



**Supplementary Fig. 2: UMAP visualization of phenotypic profiles and CD38 expression across B cell clusters.** **a** UMAP plots of $RBD^+IgG^+$ B cells from each vaccine group, with total

$IgG^+$ B cells and plasmablasts shown as reference populations. Cells from individual donors were pooled within each vaccine group for visualization and colored according to the signal intensities of the indicated parameters. **b** UMAP plots showing CD38 expression levels in the entire B cell population and in each of the eight clusters identified by FlowSOM analysis.

Supplementary Fig. 3

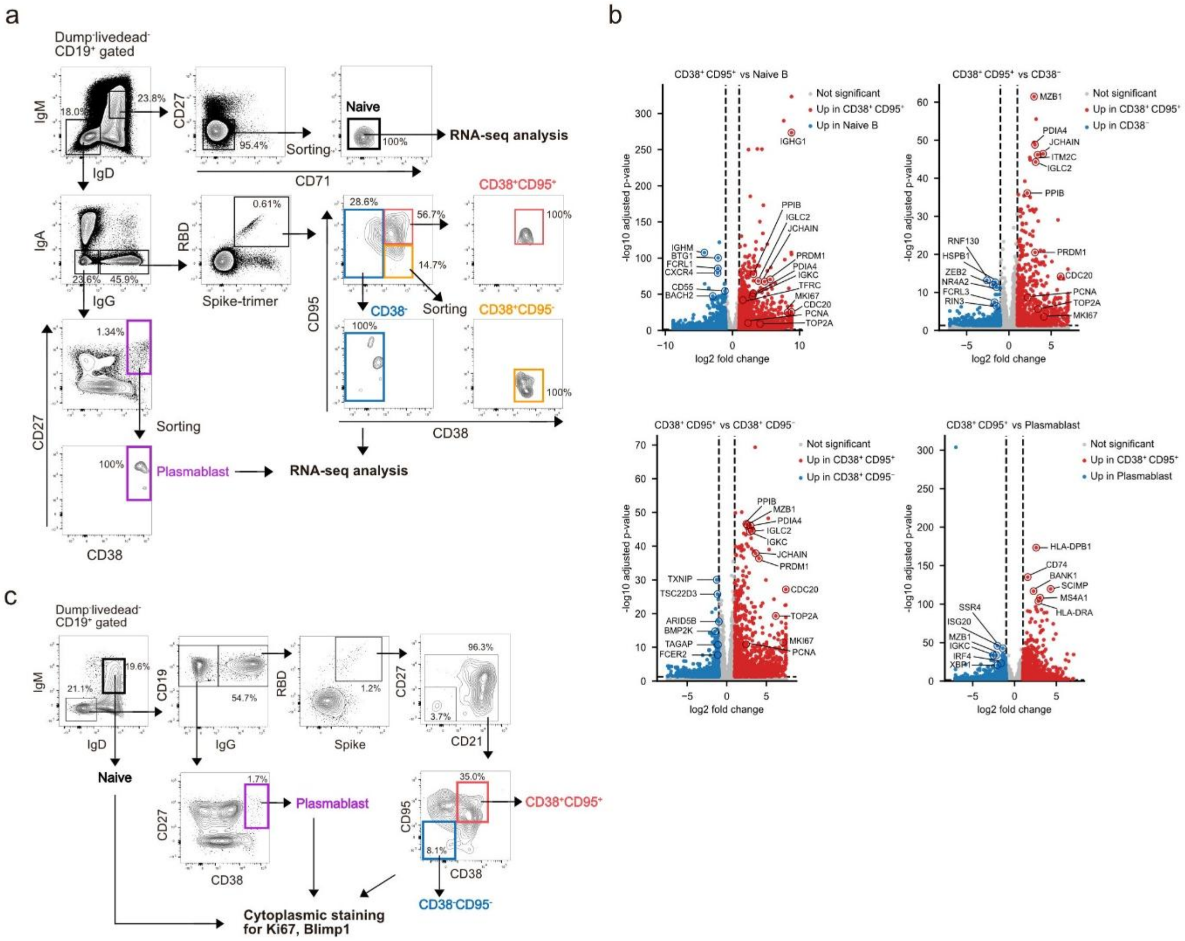


**Supplementary Fig. 3: $CD38^+CD95^+$ $B_{mem}$ cells upregulate genes associated with plasma cell differentiation and cell cycle progression.** **a** Representative flow cytometry plots showing the gating strategy and post-sort purity of naïve B cells, $B_{mem}$-cell subsets and plasmablasts isolated for RNA-seq analysis. **b** Volcano plots showing differential gene expression between $CD38^+CD95^+$ $B_{mem}$ cells and the indicated B cell populations based on RNA-seq analysis. Red and blue dots indicate genes significantly upregulated and downregulated in $CD38^+CD95^+$ $B_{mem}$ cells relative to the respective comparator populations, respectively. Gray dots indicate genes that were not differentially expressed according to the significance criteria. Selected genes are labeled. **c** Representative flow cytometry plots showing the gating strategy used to assess intracellular expression of Blimp-1 and Ki-67 in naïve B cells, $B_{mem}$-cell subsets and plasmablasts.

Supplementary Fig. 4

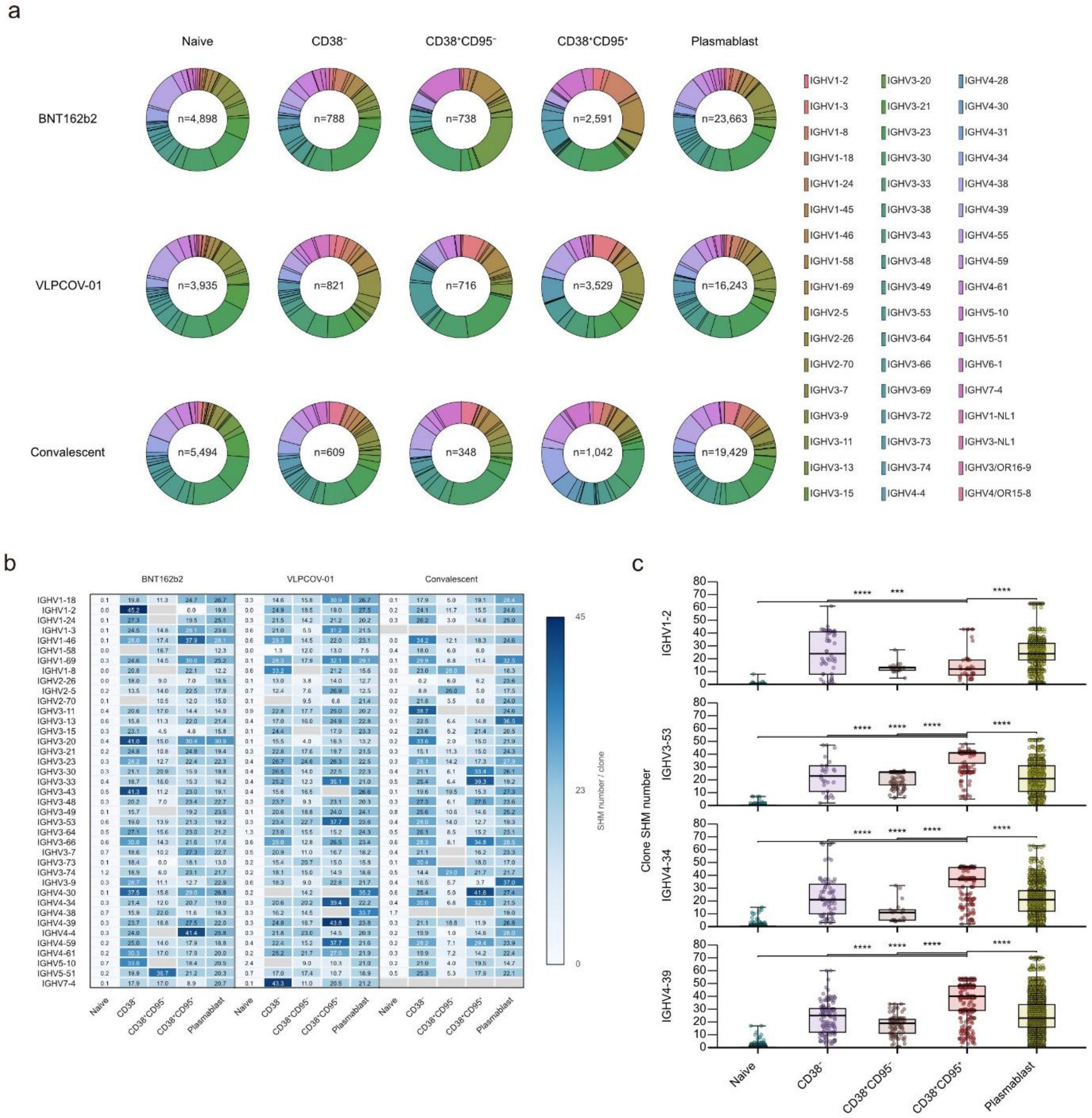


**Supplementary Fig. 4: IGHV gene usage and somatic hypermutation profiles of $CD38^+CD95^+$ $B_{mem}$ cells and other B cell populations. a** Pie charts showing the relative frequencies of IGHV gene usage in naïve B cells, $B_{mem}$-cell subsets and plasmablasts from BNT162b2- and VLPCOV-01-vaccinated donors and COVID-19 convalescent donors. Numbers at the center of each chart indicate the total numbers of sequences with assigned IGHV genes.

**b** Heatmap showing the mean number of somatic hypermutations (SHMs) per clone for each IGHV gene in the indicated B cell populations. Numbers and color intensities in each cell indicate the mean SHM counts. **c** Comparison of SHM counts for selected IGHV genes across the indicated B cell populations. Each dot represents an individual reconstructed BCR clone. Statistical analyses were performed using the Kruskal–Wallis test followed by Dunn’s multiple comparisons test (**c**). ***$P < 0.001$, ****$P < 0.0001$. Source data are provided as a Source Data file.
